# Tag-teaming to map a tough trait: Multiple syntenically conserved QTL underlie water use efficiency in *Setaria* and *Sorghum*

**DOI:** 10.64898/2026.12.18.774929

**Authors:** Prashant Bhandari, Collin Luebbert, Erica Agnew, Greg Ziegler, Philip Ozersky, Hui Jiang, Max J. Feldman, Leonardo Chavez, Louis Connelly, Allen Hubbard, Patrick Z. Ellsworth, Melinda Darnell, Jennifer F. Barrett, Noah Fahlgren, Darshi Banan, John T. Lovell, Jeremy Schmutz, Andrew D.B. Leakey, Asaph B. Cousins, Todd C. Mockler, Nadia Shakoor, Ivan Baxter

## Abstract

Improving water use efficiency (WUE) is critical for sustainable crop production. However, understanding and engineering the genetic basis of WUE has been difficult due to phenotyping challenges and low heritability. We addressed these challenges in a novel manner by adopting a quantitative genetics framework centered on aggregate analysis and orthogonal evidence, utilizing large-scale phenotyping, meta-analysis, synteny, and expression QTL mapping. We phenotyped 11,400 *Setaria* and *Sorghum* plants under well-watered and water-limited conditions in a controlled environment and performed 712 temporal genome-wide association mappings for four plant-level WUE traits: height, biomass, water used, and a statistical proxy for water use efficiency. Aggregating these results with Bayesian meta-analysis and using synteny, we identified 13 syntenically conserved QTL (scQTL). Most were syntenic within Poaceae; one extended to *Arabidopsis thaliana* and predates the monocot-dicot split. Further, 36 genes in scQTL had a significant cis-eQTL, including three syntenic gene pairs associated in both *Setaria* and *Sorghum*. All three of these genes in *Sorghum* (homologs of cytochrome c-like protein, serine/threonine kinase, and a cyclin-dependent kinase) were previously linked to leaf-level WUE (CO_2_ assimilation, stomatal conductance), whereas others lie outside common WUE pathways. These findings provide robust new evidence of conserved genetic targets that govern growth and physiological responses to water deficit. Despite the challenges of assaying and exploring WUE, these efforts highlight the potential of cross-species applications to improve WUE in *Sorghum* and other crops, while demonstrating a framework for dissecting tough traits.

## Introduction

Water is a major limiting factor in agriculture, particularly for bioenergy feedstocks intended for cultivation on marginal lands (Gheewala et al. 2011; Rockström et al. 2014; Davis et al. 2018). Improving whole-plant water use efficiency (WUE), the ratio of carbon gained to water lost, has been recognized for over a century as a crucial target for crop improvement to achieve economic viability and environmental sustainability (Shantz 1917; Flexas et al. 2013; Leakey et al. 2019). While selective breeding and improved agronomy have raised yields, it is debatable if the total amount of biomass produced per unit of water used has increased (Richards et al. 2002; Blankenagel et al. 2018; DeLucia et al. 2019; Rotundo et al. 2025). Instead, yield gains are often associated with increased leaf-level water use (Condon et al. 2004; Koester et al. 2016), and understanding of the underlying genetics of WUE is still poor (Leakey et al. 2019).

WUE has been defined and studied across multiple scales [as extensively reviewed in (Leakey et al. 2019)], ranging from field- to canopy- to plant- to leaf-level measurement. Traditionally, WUE improvement efforts in the field have relied on traits that have been correlated with WUE, like stable isotope composition, plant vigor, leaf area, flowering time, and disease resistance (Keatinge and Cooper 1983; Condon et al. 2004). While valuable for phenotypic selection in some cases, this approach often fails to identify resource-use-efficient lines that also show high biomass production (Condon et al. 2004). It also provides limited insight into the underlying genetics impacting WUE.

Genetic mapping of WUE is also challenging because the trait is difficult to phenotype reliably. Due to the functional significance of the trade-off between carbon gain and water use, variation in WUE is constrained. Variants with extremely high or low WUE potentially face severe fitness penalties in terms of low biomass production or excessive water loss, are unlikely to survive, and are therefore absent from germplasm collections. Measuring such constrained variation is particularly difficult for plant-level WUE in field conditions, where WUE is sensitive to many environmental factors (Leakey et al. 2019), and environmental heterogeneity reduces its heritability.

To help address such phenotyping challenges, researchers have implemented high-throughput phenotyping in controlled environments, combining image analysis tools (e.g. PlantCV) that leverage computer vision techniques to estimate biomass from images with automated weighing and watering to measure water use (Fahlgren et al. 2015a; Feldman et al. 2017; Ellsworth et al. 2020; Yang et al. 2020; Zhang et al. 2022b; Agnew et al. 2024; Ginzburg et al. 2024; Gosa et al. 2019; Hammer et al. 2021; Zhi et al. 2022). Because plant size and water use are strongly correlated, the most informative measure of plant-level WUE is a statistical proxy (WUE.resid), which is a genotype-specific residual derived from a linear model of water used and plant size (Feldman et al. 2018). By capturing deviations from the expected size–water relationship, WUE.resid isolates the component of WUE that is largely independent of plant size while retaining substantial heritability, making it a more desirable metric than a ratio of biomass and water use. Therefore, we use WUE.resid as the measure of plant-level WUE in this study.

We previously employed such approaches to identify numerous QTL in a biparental population (*S. italica* x *S. viridis*) (Feldman et al. 2018). While the approach proved feasible for a large population, the QTL identified were characterized by large genomic intervals owing to limited recombination, which made candidate gene identification difficult, and the population sampled only a small number of alleles from existing natural variation in the species.

Mapping panels that exploit historical recombination events and leverage existing variation across accessions may overcome these limitations of linkage mapping. In *Sorghum*, the Bioenergy Association Panel (BAP) (Brenton et al. 2016) and Gates panel (Morris et al. 2026) have been instrumental in studying biomass, architecture, and various agronomic traits. Similarly, the *Setaria* diversity panel (SDP) is composed of accessions collected across North America (Huang et al. 2014) and sequenced (Mamidi et al. 2020). These panels have facilitated comparable trait studies, but to our knowledge, have not been applied to plant-level WUE in these populations.

In addition to plant-level WUE, another common metric applied to WUE is leaf-level water use efficiency, which can be quantified either as intrinsic water use efficiency (iWUE), the ratio of net *CO*_2_ assimilation to stomatal conductance (Osmond et al. 2012), or as leaf carbon stable isotope composition δ^13^C_leaf_ (Farquhar et al. 1982). Our previous work on *Setaria* showed that the correlation between plant-level WUE and δ^13^C_leaf_ was weaker in water-limited conditions than in well-watered conditions [Figure 1 in (Ellsworth et al. 2020)]. This weaker correlation likely occurs because plants under water deficit undergo numerous physiological changes beyond stomatal closure and reduced photosynthesis, including growth inhibition, altered hormone levels, changes in nutrient uptake, and root growth. Additionally, there is heterogeneity in iWUE across leaves and canopy positions (Medrano et al. 2015). This suggests that whole-plant responses are unlikely to be fully captured by single leaf-level iWUE measures and integrated iWUE measures across plants are logistically intractable. In some cases, plant-level studies can complement leaf-level studies. In *Setaria*, for instance, linkage mapping in the same biparental population identified co-localizing QTL for plant-level WUE (Feldman et al. 2018) and δ^13^C_leaf_ (Ellsworth et al. 2020). In *Sorghum*, Ferguson et al. (2021) and Pignon et al. (2021) identified candidate genes associated with leaf-level WUE traits; extending research to plant-level measurements might further validate these findings and demonstrate similarity and dissimilarity in linked genomic regions impacting different scales of WUE.

**Figure 1:**
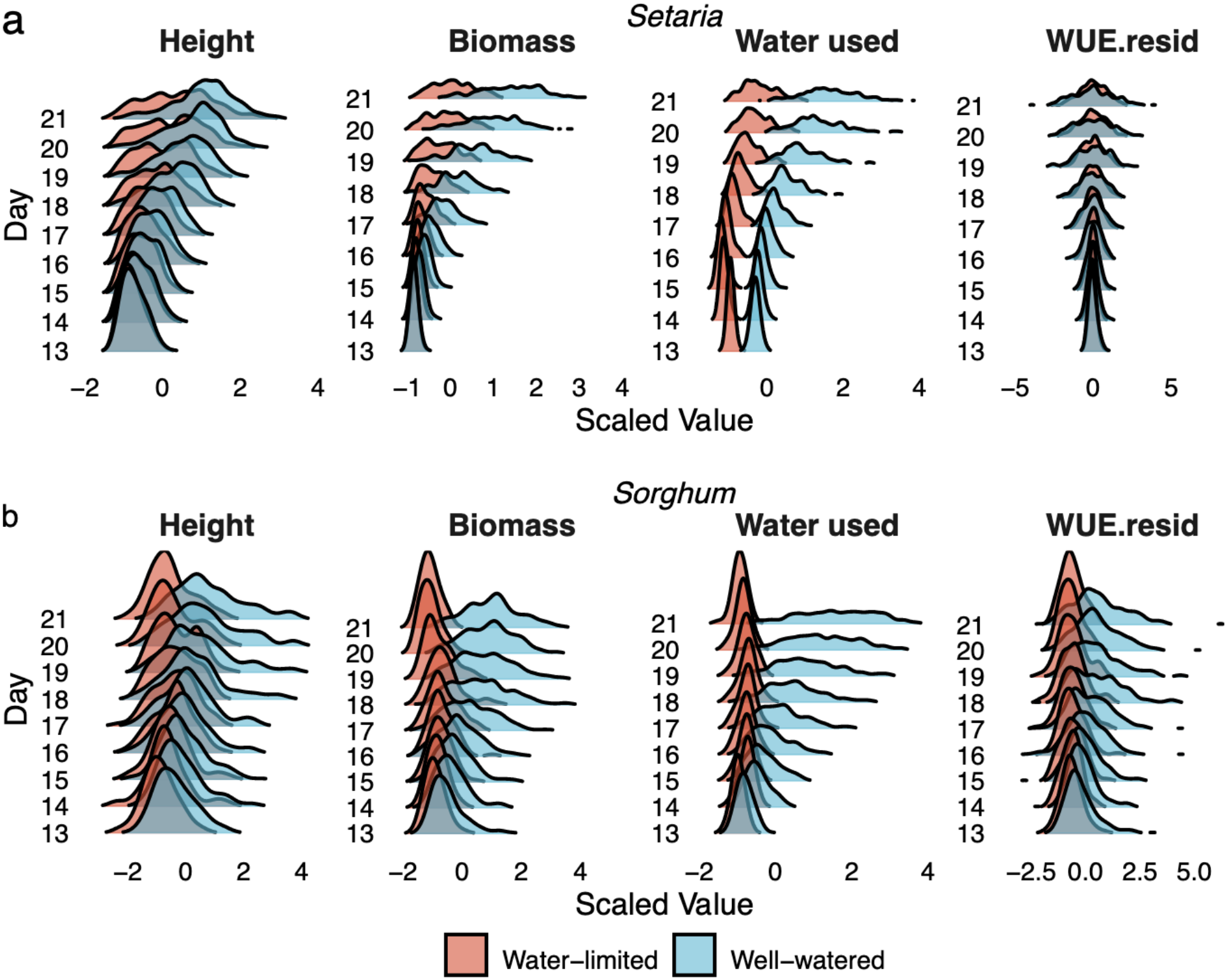
Phenotypic distribution of four plant water use efficiency traits across different time points in (a) *Setaria* (top) and (b) *Sorghum* (bottom) under either water-limited (red) or well-watered (blue) conditions. Plants were phenotyped in the Bellwether phenotyping facility at Donald Danforth Plant Science Center. Height and biomass accumulation per day was estimated from image analysis using PlantCV. Water used per day was estimated using gravimetric methods. WUE.resid is a residual of a linear model from regression between biomass accumulation and water used. The x-axis shows z-score normalization (mean=0, s.d=1) of each phenotype. Day represents the number of days after planting. One representative experiment is shown for each species (*Setaria* experiment IB005; *Sorghum* experiment TM021). Details of all experiments are provided in Supplementary Table S1.

More broadly, despite over a century of work, the link between genotype and phenotype is still a central and challenging question in biology (Johannsen 1911; Schneider et al. 2026). Genome-wide association (GWA) mapping has emerged as a powerful approach to identify genetic variants associated with phenotypes (Myles et al. 2009; Brachi et al. 2011; Korte and Farlow 2013; Wallace et al. 2014; Tibbs Cortes et al. 2021). However, GWA mapping of complex traits often lacks statistical power to detect small-effect loci, so true associations can be missed (Yu et al. 2008; Myles et al. 2009; Korte and Farlow 2013; Visscher et al. 2017). In addition, confounding factors like population structure can cause spurious associations (Korte and Farlow 2013; Tibbs Cortes et al. 2021).

Several strategies have been developed to address these challenges (Kliebenstein 2009; Tardieu et al. 2017; Schaefer et al. 2018; Urbut et al. 2019; Miao et al. 2020; Mural et al. 2021; Whitt et al. 2026). For instance, Bayesian meta-analysis approaches, such as Multivariate Adaptive Shrinkage (MASH), can leverage information across multiple experiments or conditions or treatments to enhance statistical power (Urbut et al. 2019; Mural et al. 2021). It enables aggregate analysis of many comparable experiments rather than a single large-scale study. Moreover, loci identified as significant in multiple species can be projected into the synteny between the genomes to identify evolutionarily conserved QTL (Paterson et al. 1995; Lin et al. 2012; Mace et al. 2013; Chen et al. 2016; Mauro-Herrera and Doust 2016; Zheng et al. 2020; Lovell et al. 2022). This synteny-based approach provides an evolutionary constraint that substantially reduces false positives, as genetic regions syntenically conserved across species and associated with the same trait are more likely to represent true functional elements and less likely to be confounded by population structure of a species. Expression quantitative trait loci (eQTL) mapping can help prioritize candidate genes from the syntenic gene pairs by linking DNA variants to gene expression (Kliebenstein 2009; Zhu et al. 2018; Li et al. 2020).

*Sorghum bicolor* and *Setaria viridis* are model *C*_4_ plants for investigating plant biology and complex trait genetics in bioenergy feedstocks (Kresovich 1982; Rooney et al. 2007; Bennetzen et al. 2012; Mullet et al. 2014; Doust et al. 2019). *Sorghum bicolor* represents a major agronomic crop with an extensive history of both natural and artificial selection, while *Setaria viridis*, commonly known as green foxtail, is a model C_4_ grass that is primarily a weedy species shaped by natural selection. Despite these distinct evolutionary histories, *Sorghum* and *Setaria* share a high degree of genome synteny (Lovell et al. 2022), and both are drought-tolerant, making ideal complementary systems for identifying syntenically conserved genomic regions that impact complex traits like WUE.

In this study, we test if a combination of cutting-edge methods in temporal GWA mapping, Bayesian meta-analysis, cross-species synteny analysis, and eQTL mapping can deliver a “big-data” solution to the longstanding need to understand the genetic architecture of WUE. We aim to break new ground by combining these cutting-edge methods into a quantitative genetics framework for mapping complex traits. It focuses on two model C_4_ species, which already have relatively high WUE, in order to produce knowledge that has the greatest potential application towards improvement of C_4_ bioenergy feedstocks to maximize biomass in times and places of drought stress (Leakey et al. 2009; Taylor et al. 2010; Monson et al. 2025). Meta-analysis and cross-species synteny analysis identified scQTL that impact plant-level WUE in both species. Most scQTL were syntenic within Poaceae, and one extended to *Arabidopsis thaliana*, which suggests conservation of a core component of WUE that predates the divergence of monocot and dicot plants. Orthogonal evidence from expression QTL mapping prioritized high-confidence candidate genes, some previously linked to leaf-level WUE in *Sorghum* and others outside common WUE pathways. These results demonstrate a new approach to mapping previously intractable traits, resolve conserved elements of the genetic architecture of WUE, and offer genetic targets for improvement of WUE in bioenergy *Sorghum*, with potential applications across more diverse species.

## Results

### High-Throughput Phenotyping Captures Plant-Level WUE Variation in *Setaria* and *Sorghum*

To quantify plant-level WUE traits, we phenotyped 11,400 *Setaria* and *Sorghum* plants in 10 controlled environment experiments. These included one *Setaria* association panel (Mamidi et al. 2020) and two *Sorghum* association panels [referred to here as BAP and Gates; (Brenton et al. 2016; Morris et al. 2026)] grown on the Bellwether phenotyping system (Supplemental Table 1). The Bellwether system allowed for multiple watering regimes while keeping environmental variables such as day length, temperature, and humidity comparable within and between experiments (Supplementary data S1). While the length and timing of analysis varied from experiment to experiment, each plant was monitored for >6 days, with most plants spending 10-20 days on the system. In total, we collected >300,000 images and >200,000 weight/watering measurements. We used PlantCV (Fahlgren et al. 2015a), a computer-vision based image analysis software, to measure plant height and pixel area from the images and combined with weight/watering measurements to derive 4 traits: height, biomass accumulation, water used, and WUE.resid (Figure 1). Biomass accumulation and water used represented the gain over the preceding 24 hours.

Overall, we observed significant effects of both genotype and treatment. Under well-watered conditions, biomass accumulation relative to water used varied within populations from 1.8-fold to 2.7-fold for *Setaria* and from 1.6-fold to 2.3-fold for *Sorghum*, and under water-limited conditions from 1.9-fold to 2.4-fold and from 1.6-fold to 2.5-fold, respectively. Under water limitation, mean biomass accumulation relative to water used ranged from 9% lower to 21% higher than under well-watered conditions for *Setaria* and from 20% lower to 2% higher for *Sorghum* BAP. The water-limitation in the Gates experiment was so strong that many genotypes arrested growth, making reliable measures of biomass accumulation difficult (Supplementary Figures S2-3). We estimated broad-sense heritability of the phenotypes of interest for both species across experiments on a genotype-mean basis. Height and biomass were moderately heritable (0.5-0.54 in *Setaria*, 0.27-0.42 in *Sorghum*), while water used had lower heritability (0.14–0.17 in Setaria, 0.18–0.24 in Sorghum). WUE.resid was moderately heritable (0.41) in *Setaria* and had lower heritability in *Sorghum* (0.08–0.13) (Supplementary Table 2).

### MASH Boosts GWA Mapping Results & Detects Novel Associations

To aggregate GWA mapping results from all time points and experiments, we used Bayesian meta-analysis, MASH, for the four traits of interest and estimated condition-specific effect sizes and direction of effect for each SNP. MASH identified 12,862 SNPs significantly associated [local false sign rate <0.05, a stricter analogue of the false discovery rate, requiring effects to be nonzero and correctly signed (Urbut et al. 2019), and log_10_ Bayes factor >=3 in *Sorghum* and >=5 in *Setaria;* summarizes overall evidence for non-zero effect and log_10_ Bayes factor >2 is considered decisive evidence (Kass and Raftery 1995; Lovell et al. 2021)] with at least one of the four traits. Importantly, this approach yielded over a 200-fold increase in trait-SNP associations as compared to analyses of individual experiments (Supplementary Tables 3–5). SNPs were detected across conditions more consistently in *Setaria* than in *Sorghum* (median approximately 85% and 62% of conditions). Clumping the MASH SNPs (r^2^ =0.2) led to 147 and 83 QTL in *Setaria* and *Sorghum*, respectively.

Height accounted for approximately 60% of QTL in *Setaria*, and biomass accounted for a similar fraction in *Sorghum*. WUE.resid contributed the second-largest share in both species (approximately 28% in *Setaria* and 15% in *Sorghum*). The strength of association for WUE.resid was among the highest of all other traits in both *Setaria* and *Sorghum* (Figure 2).

**Figure 2:**
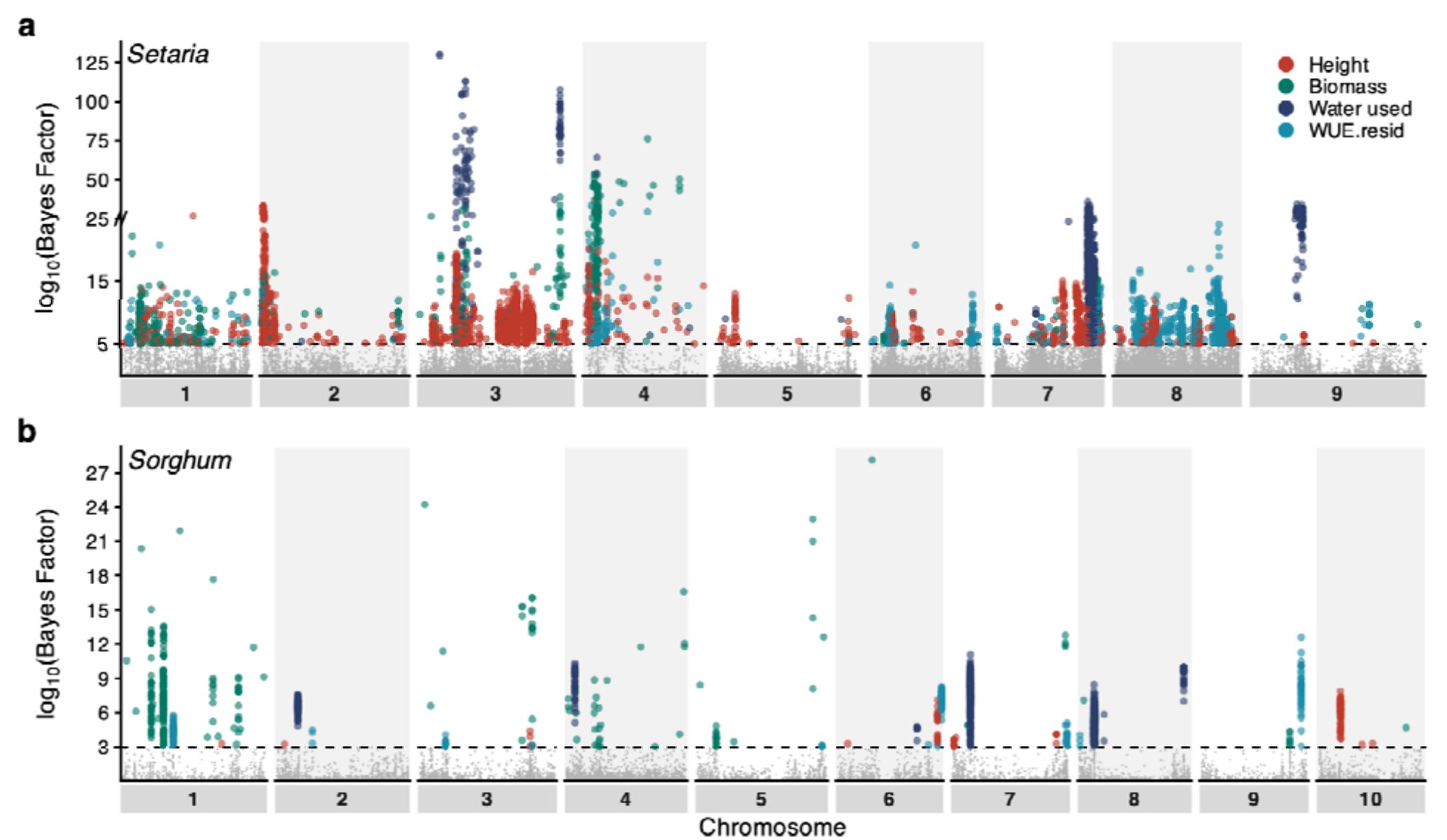
Combined *mashattan* plot [result of meta-analysis from multivariate adaptive shrinkage (MASH) visualized as a manhattan plot] of four plant water use efficiency traits in (a) *Setaria* (top) and (b) *Sorghum* (bottom). The x-axis shows the genomic position of significantly associated single nucleotide polymorphisms along the chromosomes. The y-axis shows the log_10_Bayes factor from MASH. The dotted line represents the significance threshold.

### Using Synteny as a Constraint Reduced False Positives

We used synteny between *Sorghum* and *Setaria* as an evolutionary constraint to identify 13 syntenically conserved QTL (Figure 3) and to reduce false positives due to multiple testing or population structure. For each trait, we compared the locations of significant QTL to their corresponding syntenic location in the other genome using GENESPACE (Lovell et al. 2022). A QTL was considered conserved if there was a significant QTL in each species. Four syntenically conserved QTL (scQTL) contained significant SNP associations for biomass, four for WUE.resid, three for height, and two for water used (Supplementary table S6). In *Setaria*, syntenically conserved QTL constituted from 3% (height) to 15% (water used) of the total loci identified by MASH, while in *Sorghum*, they ranged from 8% (biomass) to 25% (water used and WUE.resid) (Supplementary Figure S7).

**Figure 3:**
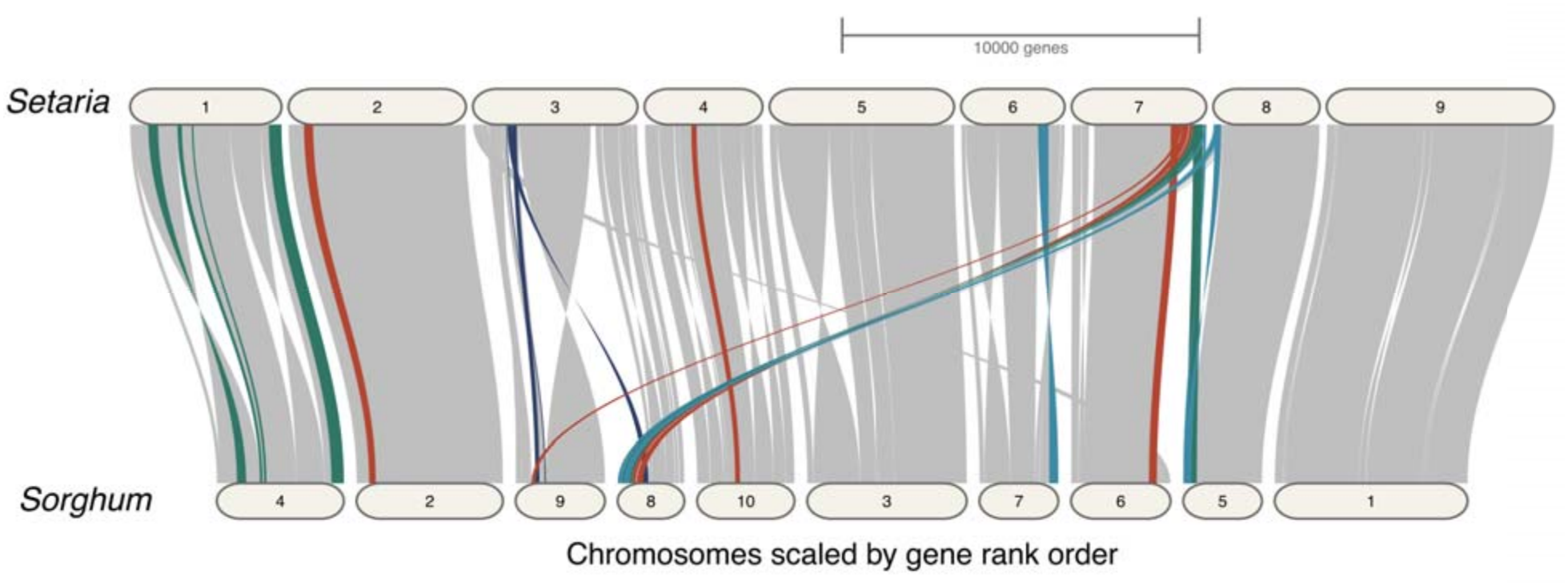
Syntenically conserved QTL (scQTL) for four plant water use efficiency traits between *Setaria viridis* (top) and *Sorghum bicolor* (bottom), shown on a riparian plot of the two genomes. Colored bands indicate the genomic positions of scQTL for plant height (red), biomass (green), water used (dark blue), and water use efficiency (WUE.resid; teal), centered on the representative SNP in the *Setaria viridis* genome (v4.1) and connected to the corresponding syntenic region in *Sorghum bicolor* (v5.1). scQTL were defined as SNPs detected as significant in a Bayesian multivariate adaptive shrinkage (MASH) meta-analysis for the same trait in both species and filtered for syntenic conservation. Gray ribbons in the background depict genome-wide synteny between the two species.

To quantify the probability of observing syntenic associations by random chance, we ran 1,000 permutations of the synteny workflow per trait using random SNPs. In each permutation, we shuffled the location of significant SNPs identified by MASH in both species. The permutation analysis produced a null distribution of syntenic SNPs (SNPs that mapped to a syntenically conserved region in both species) for each trait (Figure 4), which we compared with observed data and estimated false discovery rates (FDR) and odds ratios (the ratio of the odds of syntenic SNPs in observed data to the same odds in permuted data). The FDRs for height, biomass, water used, and WUE.resid were 0.17, 0.24, 0.13, and 0.12, respectively, and the corresponding odds ratios were 5.87, 4.08, 7.95, and 8.33. These results suggest that >80% of the scQTL are unlikely to be observed by chance and represent loci where selection likely acted on the same genes in both species.

**Figure 4:**
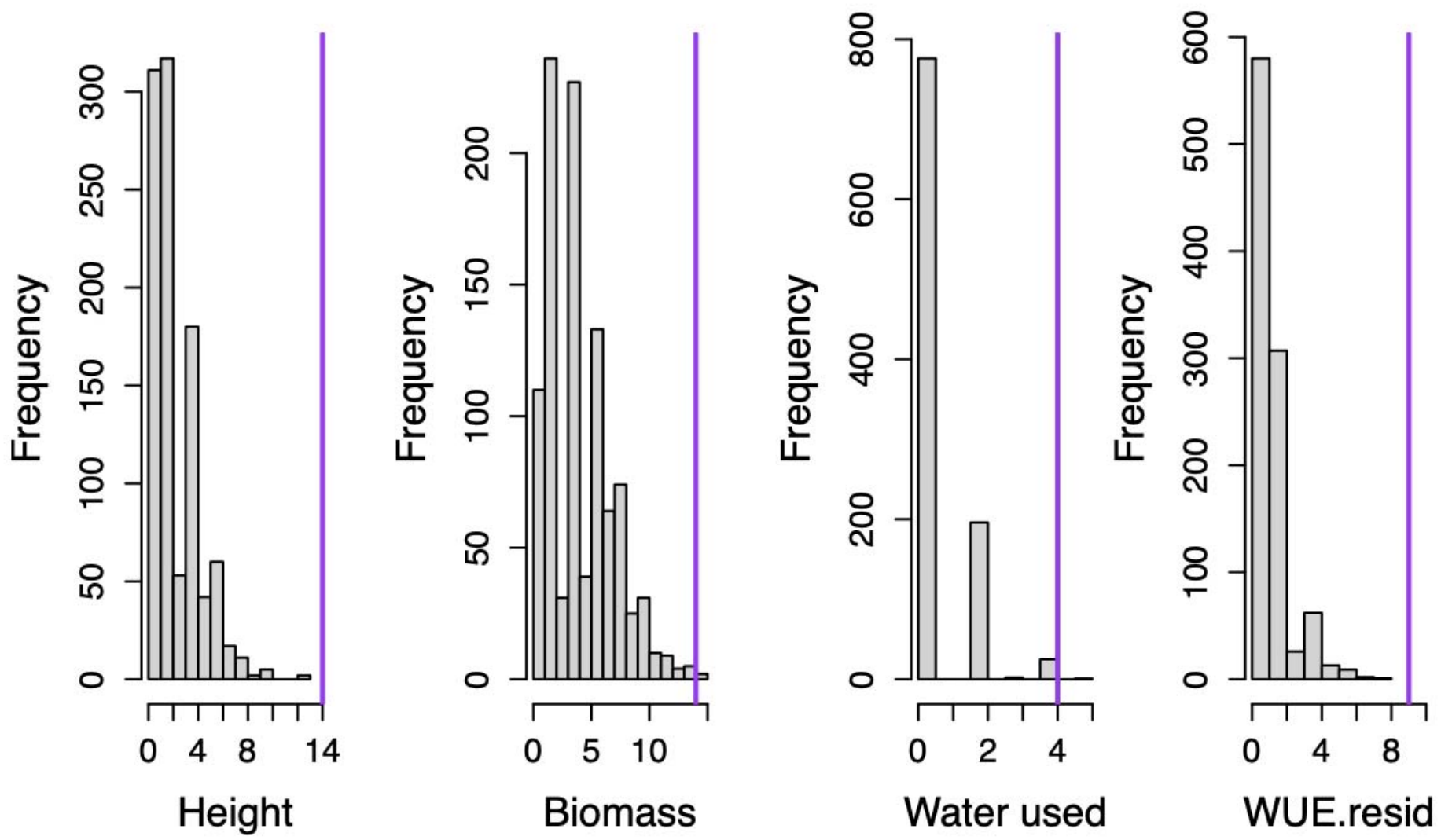
The distribution of the number of syntenic SNPs from 1,000 permutations of each of four plant water use efficiency traits obtained by sampling a random set of SNPs equal to the number of significant SNPs identified in Bayesian meta-analysis. The x-axis shows the number of syntenic SNPs in a permutation of both *Setaria* and *Sorghum*. The y-axis shows the frequency of each value. The vertical purple line indicates the actual number of syntenic SNPs in the observed data.

### Genomic Conservation Across Plants

As water use and its component traits are likely to be under selection in many plant species, we looked to see if the 13 syntenically conserved QTL were in regions that show synteny across diverse plant lineages. For each scQTL, we tested if the representative *Sorghum* SNP (± 300 kb) overlapped a syntenic block shared between *Sorghum* and each of 17 plant genomes (Supplemental data 3). We found that all 13 scQTL were syntenically conserved within the Poaceae family, with exceptions in *Miscanthus sinensis* (scQTL 2) and *Hordeum vulgare* (scQTL 1, 5, 6, 9 and 10). One locus, *scQTL12,* demonstrated conservation across both monocot and dicot plants, including the distantly related *Arabidopsis thaliana* (Figure 5).

**Figure 5:**
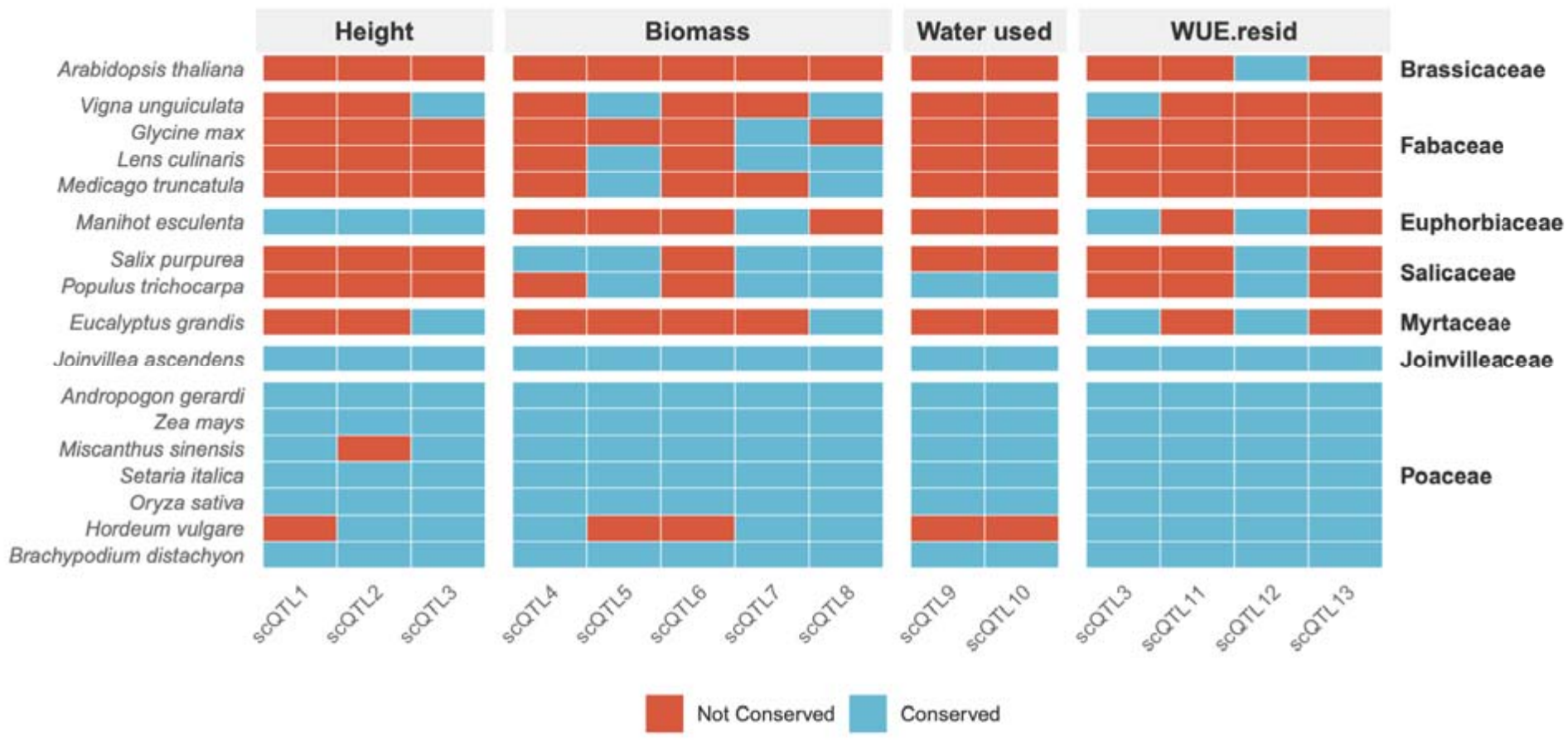
Conservation of 13 scQTL detected for the indicated plant water use efficiency traits across diverse plant lineages. For each scQTL, representative Sorghum SNP (± 300Kb) was compared with other genomes and overlap between syntenic blocks scored as presence (blue) or absence (red). Syntenic blocks were identified in a joint GENESPACE analysis of 19 genomes.

### Identifying Candidate Genes

To identify cis-acting candidate genes from all 13 syntenically conserved QTL, we conducted cis-eQTL mapping. This analysis was performed on the bulk transcriptome of the three youngest fully expanded leaves pooled together at growth stage V3-V5, including one experiment from *Setaria* (IB008) and *Sorghum* (IB009). We identified 29 genes in *Setaria* and 7 genes in *Sorghum* that met the significance threshold (-log_10_P >7, with the associated SNP located either 150kb or 500kb from the gene start co-ordinate in *Sorghum* and *Setaria*, respectively) (Supplementary Tables S7-8). However, only three of the total syntenic gene pairs met the significance threshold in both species (Figure 6 c-h): gene pair 1 for biomass (scQTL7; Sevir.1G369200 & Sobic.004G342100; Figure 6 c and f), gene pair 2 for height (scQTL1; Sevir.2G055500 & Sobic.002G051000; Figure 6 d and g), and gene pair 3 for WUE.resid (scQTL12; Sevir.6G215250 & Sobic.007G207700; Figure 6 e and h).

**Figure 6:**
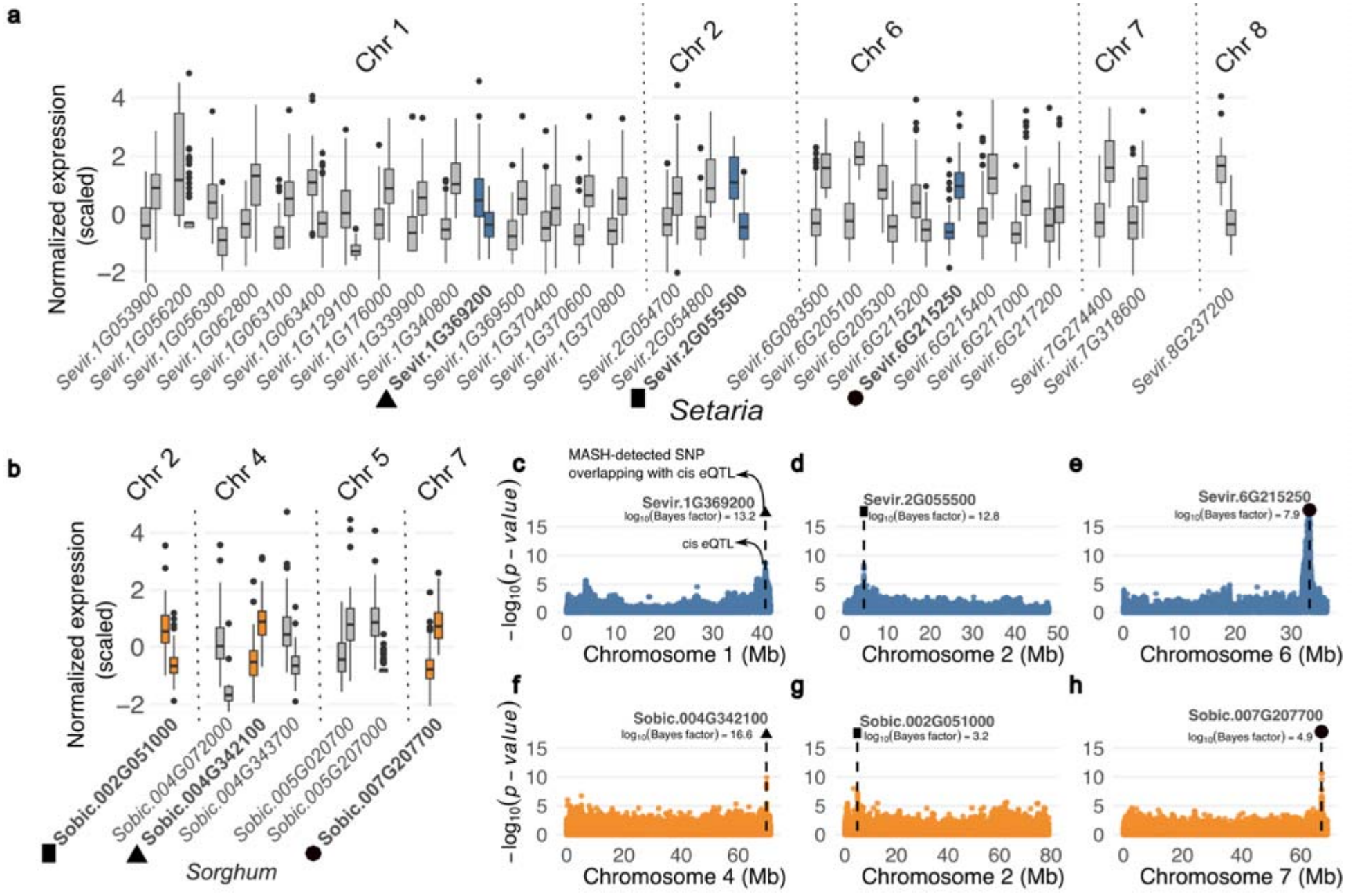
Cis-eQTL mapping of genes in scQTL. Allelic effects of representative SNPs on the expression of genes with cis-eQTL in (a) *Setaria viridis* and (b) *Sorghum bicolor*. Y-axis shows scaled, quantile-normalized gene-expression values. Colors (blue, *Setaria*; orange, *Sorghum*) and symbols (▴,∎,□) indicate syntenic gene pairs with significant cis-eQTL in both species and without a cis-eQTL in one of the species (gray). (c–h) Manhattan plots of cis-eQTL associations for three syntenic gene pairs in *Setaria* (c, d, e) and *Sorghum* (f, g, h), colored as in a and b. Y axis shows −log₁₀(P) of SNP associations across a chromosome (Mb). The syntenic gene pairs shown are (c, f) Sevir.1G369200 (Chr 1) and Sobic.004G342100 (Chr 4), associated with biomass (scQTL7); (d, g) Sevir.2G055500 (Chr 2) and Sobic.002G051000 (Chr 2), associated with height (scQTL1); (e, h) Sevir.6G215250 (Chr 6) and Sobic.007G207700 (Chr 7), associated with plant water use efficiency (WUE.resid; scQTL12). Dashed vertical lines represent gene start coordinates. MASH-significant SNPs near each gene are annotated with their log₁₀ Bayes factor values.

Gene pair 1 is predicted to be involved in electron transfer activity or heme binding and gene pair 2 in ATP binding or protein serine/threonine kinase activity. Gene pair 3, which is present in the interval of *scQTL12*, had a corresponding syntenically constrained ortholog (AT1G76540) in *Arabidopsis*. AT1G76540 encodes CDBK2, a cyclin-dependent protein kinase that regulates the G2/M transition in mitosis and has been reported to bind to cyclin. CDBK2 is expressed in the shoot meristem, young leaves and vascular tissue during the G2/M phase and is essential for shoot apical meristem organization and hormone signaling (Berardini et al. 2015; Luo et al. 2023).

## Discussion

This study applied a novel quantitative genetics framework, combining cutting-edge methods, to address the longstanding need to understand the genetic architecture of WUE and to overcome several challenges associated with identifying loci and genes that underlie it. One such challenge is the complex nature of the WUE trait, which is driven by many distinct component traits, controlled by multiple loci of small to moderate effect, and environmentally sensitive, leading to strong genotype-by-environment interactions (Hammer et al. 1997; McKay et al. 2008; Geetika et al. 2019; Leakey et al. 2019).

One quantitative genetic approach to identifying small-effect loci is to increase sample size in genome-wide association (GWA) mapping. Human geneticists have taken this route, assembling consortia with millions of individuals (Karlsson Linnér et al. 2019). In contrast, plant geneticists face a more complicated challenge, as available genotypes are limited, and phenotyping large populations can be slow or impractical. Even when researchers have phenotyped relatively large plant populations for GWA mapping of WUE related phenotypes [e.g. n=869, Sorghum (Ferguson et al. 2021) ;n=659, Sorghum (Pignon et al. 2021); n=731, Maize (Yi et al. 2023); n=373, Soybean (Dhanapal et al. 2015); n=330, Arabidopsis (Dittberner et al. 2018)], few, if any, SNPs were statistically significant after correction for multiple testing.

To address this issue, we adopted a novel strategy. Instead of a single large experiment, we phenotyped 10 comparable experiments (average n=240) and conducted parallel meta-analyses of GWA mapping in *Setaria viridis* and *Sorghum bicolor* to aggregate genetic effects across experiments. We then supported the resulting associations with two orthogonal lines of evidence: cross-species synteny, used to identify syntenically conserved QTL (scQTL) affecting the same trait in both species, and cis-eQTL mapping of syntenic gene pairs, used to prioritize candidate genes.

Meta-analysis increases statistical power by combining effect estimates across studies (Smith and Glass 1977; Glass 2015; Gurevitch et al. 2018). In plant quantitative genetics, it has been used to study genotype-environment interactions (Katz et al. 2022; Said et al. 2022; Napier et al. 2023), pleiotropy (Mural et al. 2021; Boatwright et al. 2022), cis-eQTL activity (Wang et al. 2022; You et al. 2023), adaptation (Lovell et al. 2021; Hu et al. 2022; Zhang et al. 2022a), synthesize historical multi-location trials (MacQueen et al. 2020), and integrate QTL from published studies (Goffinet and Gerber 2000; Veyrieras et al. 2007; Mace and Jordan 2011; Sosnowski et al. 2012; Yang et al. 2021).

Here, we conducted meta-analysis as a method to identify genetic effects from comparable experiments conducted in the same phenotyping platform. By learning covariance matrices that capture patterns of sharing, MASH integrates information across experiments, allowing detection of small-effect QTL that are inaccessible to single-experiment analyses. Our large dataset enabled us to identify genomic regions that were consistently linked with a trait across multiple time points or experiments. This ultimately minimized false positives, one of the greatest challenges in GWA studies (Korte and Farlow 2013). Overall, we found that large data aggregation from HTP coupled with meta-analysis can be a powerful alternate strategy to tackle complex traits.

Cross-species comparison, in which a trait maps to an evolutionarily conserved region, provides orthogonal evidence that the region may harbor functionally relevant variation (Mace et al. 2013; Chen et al. 2016; Zheng et al. 2020; Sahay et al. 2024; Whitt et al. 2026). In this study, we leveraged synteny between *Setaria* and *Sorghum* to identify 13 scQTL that impact the same plant-level WUE traits (Figure 3). To assess whether these scQTL impact WUE in both species, we compared them with the major QTL identified in Feldman et al. (2018) (plant-level WUE traits, *Setaria* biparental population on the Bellwether platform), as well as linked genomic regions identified in Ferguson et al. (2021) and Pignon et al. (2021).

Remarkably, scQTL12 (WUE.resid) was detected across all three studies. In Feldman et al. (2018), this locus (designated 7@99) impacted biomass, water used, and plant-level WUE. The same 7@99 region was also associated with leaf-level WUE (δ^13^C_leaf_) under well-watered conditions in Ellsworth et al. (2020), and it co-localized with panicle emergence under field conditions in Banan et al. (2018) and Prakash et al. (2021). In Ferguson et al. (2021), this locus was linked to stomatal density and specific leaf area, while in Pignon et al. (2021) it was associated with steady-state and dynamic stomatal conductance (gs). Furthermore, the scQTL12 locus is syntenically conserved across plants, including Arabidopsis (Figure 5), which suggests the conservation of core components of WUE that predate monocot-dicot split. Together, the repeated recovery of scQTL12 across independent mapping populations, different scales of WUE phenotypes, and diverse species makes this region a high-confidence target for genetic improvement of WUE.

In addition to providing orthogonal evidence, using synteny as a constraint reduced false positives in our experiment, especially those driven by population structure.

*Setaria* and *Sorghum* differ in evolutionary history, so the chance of detecting the same QTL for the same trait in both due to population structure or by random chance is low. Permutation analysis supported this conclusion, as the false discovery rate for biomass was near 25% and for other phenotypes- was near 15% (Figure 4). Thus, while we cannot completely rule out false positives based on synteny constraint alone, the odds of randomly detecting associations for the same phenotype in two species in the syntenically conserved genomic region were low.

All three syntenic gene pairs (Figure 6 c-h) that we identified with cis-eQTL have previously been linked to leaf-level WUE traits. Sobic.004G342100 (sorghum gene in gene pair 1, biomass scQTL7; Figure 6 c and f) was previously associated with net photosynthetic *CO*_2_ assimilation, stomatal conductance, and stomatal density (Ferguson et al. 2021). Sobic.002G051000 (sorghum gene in gene pair 2, height scQTL1; Figure 6 d and g) was previously associated with the dynamic stomatal conductance during a high to low light transition (Pignon et al. 2021). Sobic.007G207700 (sorghum gene in gene pair 3, WUE.resid scQTL12; Figure 6 e and h) was previously associated with intrinsic water use efficiency, stomatal conductance, and the ratio of *CO*_2_ inside the leaf space to *CO*_2_ of the atmosphere (Ferguson et al. 2021), and oscillations in gs after a high to low light transition (Pignon et al. 2021). Its syntenically constrained Arabidopsis ortholog, AT1G76540, encodes CDBK2, a cyclin-dependent protein kinase that regulates the G2/M transition in mitosis and has been reported to bind to cyclin (Berardini et al. 2015; Luo et al. 2023). Other genes we identified in scQTL with cis-eQTL support did not have a clear connection to WUE (e.g., ABA or stomatal genes). Of these 36 genes (Figure 6 a-b), only four had computational pathway annotations (protein ubiquitylation, aldehyde metabolism, inositol phosphate signaling, and suberin biosynthesis). Bhaskara et al. (2022) observed a comparable pattern in the results from an Arabidopsis WUE GWA mapping, in which most candidate genes fell outside common WUE pathways. One interpretation of these results is that purifying selection constrains natural variation at ABA and stomata related genes, biasing detection toward genes outside them (Bhaskara et al. 2022). It is also possible that these candidates influence WUE indirectly, through component traits like growth, development, and plant architecture–especially considering the plant-level WUE phenotype utilized in this study.

It is worth noting that we focused on candidate genes with cis-eQTL, as modifications to cis-regulatory elements are deeply conserved in grasses (Hale et al. 2026) and are, arguably, the critical driver of evolutionary innovation (King and Wilson 1975; Carroll 2008). However, genes in scQTL could harbor coding changes or be controlled by trans-eQTL (Lovell et al. 2018), which our approach may not prioritize as the top candidates. Nevertheless, the convergence of multiple lines of evidence makes these genes high-confidence candidates for functional validation.

We also analyzed the overlap between genes in loci detected in a species (either in *Setaria* or *Sorghum*), candidate genes from Ferguson et al. (2021) or Pignon et al. (2021), and Arabidopsis orthologs with water use related functions. We found three *Sorghum* genes and over 50 *Setaria* genes that were associated with various physiological processes, including stomatal and epidermal cell development, stomatal opening/closing, leaf and vasculature development, and chlorophyll production and photosynthesis (Supplementary Table 11). For example, Sevir.1G293200 (sorghum ortholog Sobic.004G268700), which was detected for WUE.resid in this study, was also detected for elements of dynamic stomatal conductance (Pignon et al. 2021). This gene is an ortholog of the Arabidopsis gene AT4G19230, which encodes abscisic acid 8’-hydroxylase 1 and is involved in stomatal opening/closing mechanisms (Okamoto et al. 2009). Thus, the list of genes identified in this study represents a rich source of candidates that can be evaluated based on conservation, molecular function, and other biological features.

The scQTL identified in this study were widely conserved across plants, particularly within the grasses. This pattern is consistent with the conservation of agronomic-trait architecture across grass species, in which major QTL for agronomic phenotypes consistently localize to syntenic regions (Paterson et al. 1995; Lin et al. 2012; Mace et al. 2013; Mauro-Herrera and Doust 2016). While we did not directly quantify WUE in other species, the syntenic conservation of these QTL means that researchers working on related crops can leverage our findings to prioritize candidate regions in their own systems. This approach may be particularly valuable for orphan or under-resourced crops where HTP infrastructure, large mapping populations, or funding constraints limit the feasibility of de novo QTL discovery for complex traits like WUE. Whether the syntenic conservation reflects shared ancestral variation or parallel selection for high WUE remains to be tested. Further, this large-scale quantification of plant-level WUE in these two key C_4_ grasses can serve as a foundational resource for the community.

Plant physiologists, for instance, can sample new extreme genotypes and ask if this variation translates to mechanistic leaf-level changes. Breeders who struggle to reliably phenotype WUE in the field will gain an informed starting point for pyramiding WUE with other target phenotypes. Whereas geneticists studying molecular phenotypes such as proteomics or metabolomics can test whether those phenotypes impact WUE.

In conclusion, the quantitative genetics framework presented here provides a tractable path to mapping complex traits in plant systems. Applied to plant-level WUE in *Setaria* and *Sorghum*, it resolved conserved elements of the genetic architecture of WUE, identified syntenically conserved QTL and high-confidence candidate genes that overlap with previously reported WUE candidate genes, and revealed novel candidates outside common WUE pathways. These candidates provide cross-species targets for genetic improvement of plant water use efficiency.

## Materials and Methods

### Plant Materials

We conducted ten experiments with two water treatments using three diversity panels in *Setaria* and *Sorghum*. For *Setaria*, four experiments (IB004, IB005, IB007, and IB008) were conducted using the *Setaria* Diversity Panel (SDP), described in Mamidi et al. (2020). IB004, IB005, and IB008 included well-watered and water-limited treatments (Supplementary Table S1). IB004, IB005, IB007, and IB008 included 255, 272, 276, and 232 genotypes, respectively. For *Sorghum*, the Bioenergy Association Panel (BAP) (Brenton et al. 2016) and the Gates panel (Morris et al. 2026) were used. All *Sorghum* experiments, except for TM026, included well-watered and water-limited treatments (Supplementary Table S1). Four *Sorghum* experiments included either full or a subset of the BAP genotypes (TM021, TM022, TM026, and IB009), and in two experiments (TM027 and TM028), the Gates panel was used. Experiments TM021, TM022, TM026, IB009, TM027, and TM028 included 190, 190, 380, 232, 190, and 190 genotypes, respectively.

To ensure consistency in environmental variables, all experiments were conducted in controlled growing conditions at the Donald Danforth Plant Science Center’s Bellwether phenotyping facility. *Setaria* experiments were loaded onto the Bellwether phenotyping facility at the 2-3-leaf stage, 7 days after planting (DAP). *Sorghum* experiments, TM026, TM027, and TM028, were loaded at 1 DAP, TM021 and TM022 at 11 DAP, and IB009 at 14 DAP. We followed the methods described in Feldman et al. (2017). Briefly, plants were rotated each night automatically such that each lane shifted half its width over and up in order to reduce edge effects of possible microclimates within the growth chamber, exposing all plants equally to both edge and center positions. Temperature and humidity were measured at four points within the growth chamber using HOBO sensors, two above the plant canopy and two below the plant canopy and conveyer belts. Across the 10 experiments, plants were grown under one of two setpoint regimes [31°C day/21°C night at 40% RH (experiments IB004, IB005, IB007, IB008, IB009), or 32°C day/22°C night at 60% RH (experiments TM021, TM022, TMO26, TM027, TM028)] with a 14-hour photoperiod. Climate measurements from HOBO sensors (LI-COR, Inc.) positioned above and below the canopy showed that conditions were comparable within and across experiments at matched setpoints. Temperature and humidity were consistent across the chamber, with a median standard deviation of 0.3°C and 1.2%. Below the canopy, the median standard deviation was 0.3°C and 1.6%, and at night, 0.6°C and 3.5%. Together, these data suggest consistency across the growth chamber. (Supplement data 1).

### Image Analysis, Phenotyping, and Heritability

Plant height and biomass were estimated from image data using PlantCV (v4.2.1) software (Fahlgren et al. 2015b; Gehan et al. 2017; Schuhl et al. 2026). The accuracy of these phenotypic measurements has been assessed in multiple studies (Fahlgren et al. 2015a; Feldman et al. 2017, 2018; Agnew et al. 2024). Height was calculated as the distance from the top of the plant to the soil level. Biomass accumulation was estimated by measuring the increase in pixel area between consecutive days. Plant water use (i.e., whole-plant transpiration and evaporation) was assessed by weighing pots between watering events (twice a day). Evaporation was minimized using plastic covers on the soil in the *Setaria* experiments. Biomass and water used represent the gain over the preceding 24 hours. Cumulative values of biomass and water used were smoothed before estimating the daily changes, using loess function from the R package stats (v4.2.2) (R Core Team 2022). Mean, median, variance, and standard deviation were calculated using base R functions mean, median, var, and sd, respectively.

Water use efficiency (WUE.resid) was calculated as a genotype-specific residual from a linear model of biomass gain per day as a function of daily water used, to account for the correlation between plant size and water use (Feldman et al. 2018). WUE.resid captures those components of biomass that are independent of water used. Models were fitted using lm and add_residuals functions from R packages stats (v4.2.2) (R Core Team 2022) and modelr (v0.1.11) (Wickham 2023), respectively. For genome-wide association mapping, scaled median trait values per genotype were used. Data processing was performed using the R package pcvr (v0.1.0) (Sumner et al. 2023) and custom scripts using base R, tidyverse, and futureverse functions (Wickham et al. 2019; Bengtsson 2021; Krantz 2022; R Core Team 2022).

Broad-sense heritability was estimated using a genotype mean basis. For each treatment and experiment, phenotypic values were regressed on genotypes using the lmer function from the R package lme4 (version 1.1-35.5) (Bates et al. 2014). The proportion of variation explained by genotypes (Vg) to the total variation (Vt) was calculated. Heritability was then estimated as the ratio Vg/Vt.

*Sorghum* showed numerous within-genotype outliers in plant size. Hierarchical clustering was done to group plants based on growth shape using the dynamic time warping algorithm, as implemented in the R package dtwclust (v1.23-1) (Giorgino 2009). The optimal number of clusters was determined using majority voting from methods implemented in the R package NbClust (v3.0.1) (Charrad et al. 2014). Growth curves within each cluster were examined to assess the impact on biomass heritability, and outliers were removed from subsequent analysis. *Setaria* did not exhibit such outliers and therefore did not require the clustering approach.

### Genotype Data, Population Genomics, and Genome-wide Association Mapping

We used whole-genome sequences of genotypes from three diversity panels, SDP, BAP, and Gates, which were obtained from (Brenton et al. 2016; Mamidi et al. 2020; Morris et al. 2026), respectively. *Setaria* genotypes were first aligned to *Setaria viridis* v2.1 and then lifted over to *Setaria viridis* v4.1 using minimap2 (Li 2018) and transanno. *Sorghum* genotypes were aligned to *Sorghum bicolor* v5.1. Alignment and variant calling were done using bwa (version 0.7.17) and Samtools (version 1.19.2), respectively. Variants with minor allele frequency below 0.05 were filtered out.

We assessed linkage disequilibrium (LD) decay at the chromosome level and estimated local LD separately using a sliding window approach for each species using PopLDdecay (v3.42) (Zhang et al. 2019). A window of 1 Mb and step sizes of 800 kb and 200 kb were used for *Setaria* and *Sorghum* populations respectively.

For GWA mapping, a mixed linear model, as implemented in the big_univLinReg function in the R package bigsnpr (v1.12.2) (Privé et al. 2018), was used. Genomic control was applied to adjust for potential test statistic inflation, and the Bonferroni threshold (alpha =0.05) was used to assess significance. To validate the GWA mapping workflow, a known locus in *Sorghum* (*yellowseed1* for pericarp color) was replicated using phenotype data from Brenton et al.(2016) (Supplementary Figure S1). To account for population structure, principal components (PCs) were added as covariates in the mixed models. For *Sorghum*, four fixed PCs and up to six additional PCs were selected based on their correlation with a phenotype. For *Setaria*, three fixed PCs were used. The higher number of PCs in *Sorghum* was to account for its more complex population structure, as the optimal number of clusters has been reported to range from 6 to 16 (Morris et al. 2013).

### Bayesian Meta-Analysis using Multivariate Adaptive Shrinkage

Summary statistics from GWA mapping were integrated using MASH (Urbut et al. 2019) as described in Stephens (2023). Briefly, input data (GWA results from 13-21 DAP for all experiments, apart from IB009 where 15-21 DAP was used) consisting of effect sizes and standard errors were prepared using two sets of SNPs. The first set consisted of SNPs identified with a p-value *<* 1e^-4^ and detected in more than one condition in the same experiment. The second set consisted of randomly selected SNPs created by clumping all the SNPs used in GWA mapping, based on a minor allele frequency of 0.2 using the snp_clumping function from the R package bigsnpr (v1.12.2) (Privé et al. 2018). The second set represented an unbiased sample of null and non-null tests, which was used to model the amount of signal in the data. The MASH model was fit to the second subset of tests using both the canonical and data-driven covariance matrices. The posterior summaries for each SNP, including local false sign rate (lfsr) and log_10_ Bayes factor, were computed. A threshold of log_10_(Bayes factor)*>*= 5 in *Setaria* and *>*= 3 in *Sorghum,* along with lfsr < 0.05, was used. A higher Bayes factor threshold was used in *Setaria* to account for its slower LD decay compared to *Sorghum*. The choice of the significance threshold was based on Kass and Raftery (1995), which suggests values log_10_ Bayes factor > 2 as indicative of decisive evidence.

To validate the MASH workflow, GWA mapping was run on all the phenotypes from Brenton et al. (2016), including pericarp color, which has a known locus, *yellowseed1*. The summary statistics were then integrated with MASH, which detected the *yellowseed1* locus in a single condition. This detection was particularly significant as pericarp color was not phenotypically correlated with other traits in the dataset and was unlikely to have a shared genetic basis with other traits in Brenton et al. (2016)

### Detecting Synteny with GENESPACE

To identify syntenic regions between *Sorghum* and *Setaria* genomes, we used the GENESPACE software (Lovell et al. 2022) as described in Lovell (2023), which uses OrthoFinder (Emms and Kelly 2019) and MCScanX (Wang et al. 2012) in the background. Briefly, the genome files for *Setaria* (v4.1) and *Sorghum* (v5.1) were obtained from Phytozome (Goodstein et al. 2012). The parse_annotations function from the GENESPACE package was used to parse the genome annotations. The GENESPACE run was initialized using the init_genespace function, which set the necessary parameters such as the working directory, the number of CPU cores for parallel processing, and the paths to the MCScanX and OrthoFinder executables. The synteny-constrained comparative genomics analysis was performed using the run_genespace function with the initialized GENESPACE parameter object.

To quantify the false-discovery rate (FDR) of syntenic SNP pairs (mapped to a syntenically conserved region in both species), we performed 1000 permutations of the synteny detection workflow for each trait. In each permutation, we selected random markers equal in number to those identified as significant by MASH. The FDR was computed as the ratio of syntenic SNPs in permutations to actual syntenic SNPs, normalized by the total permutation count. The odds ratio was computed as the ratio of the odds of syntenic SNPs in actual data to the odds of syntenic SNPs in permuted data.

To evaluate if the scQTL identified between *Setaria* and *Sorghum* were syntenically conserved in other species, GENESPACE was run across 19 genomes in a single analysis, and pairwise overlap in syntenic regions between representative *Sorghum* SNP (±300 kb) from scQTL and other genomes was scored as conserved. These species included: *Arabidopsis thaliana* (TAIR10), *Medicago truncatula* (Mt4.0v1), *Lens culinaris* (v1), *Glycine max* (Wm82 ISU-01 v2.1), *Vigna unguiculata* (v1.2), *Manihot esculenta* (v8.1), *Populus trichocarpa* (v4.1), *Salix purpurea* (v5.1), *Eucalyptus grandis* (v2.0), *Joinvillea ascendens* (v1.1), *Brachypodium distachyon* (v3.2), *Hordeum vulgare* (Morex V3), *Oryza sativa* (v7.0), *Setaria italica* (v2.2), *Miscanthus sinensis* (v7.1), *Zea mays* (RefGenV4), and *Andropogon gerardi* (HAP2 v1.1) (Goodstein et al. 2012; Lovell et al. 2022). Syntenic block coordinates are provided in Supplemental data 3.

### eQTL mapping

Gene expression data for *Setaria* and *Sorghum* were generated and analyzed in collaboration with the Joint Genome Institute (JGI) and deposited in the JGI database (Project ID: 1255697, 1260374, 1260376, 1260378, 1260380, 1260382, 1260384, 1260386). The experiment included 91 *Setaria* genotypes from SDP grown under water-limited [45% Field capacity (FC)] and well-watered (85% FC) conditions, and 89 *Sorghum* genotypes from BAP grown under water-limited (40% FC) and well-watered (100% FC) conditions. Leaves were collected 3 days after the imposition of water restrictions, with 3-4 replicates per treatment. Read preprocessing, alignment, and initial count generation was performed as described in Singan, Vasanth R. and Lipzen, Anna and Han, James and Lindquist, Erika (2013). Briefly, raw fastq reads underwent quality control with BBDuk for artifact sequence detection via kmer matching (kmer=25, 1 mismatch tolerance), with subsequent removal of RNA spike-in reads, PhiX contamination, and reads containing ambiguous bases (N). Quality control included phred-based trimming at Q6 threshold and elimination of reads below minimum length requirements (25 bases or 1/3 original length). Processed reads were subsequently aligned to the reference genome using HISAT2 version 2.2.1 (with -k 1 parameter). Raw gene counts were generated via featureCounts utilizing gff3 annotations, with selection criteria limited to primary hits assigned to the reverse strand (-s 2 -p --primary options). Following preprocessing, data were grouped by species, treatment, and quantile normalized using the normalize.quantiles function from the R package preprocessCore (v1.60.2) (Bolstad 2013). Median values per species per gene per treatment were calculated and used to prepare phenotype files for mapping. We analyzed genes in scQTL, using expression data as phenotype and applying the same workflow described above for the GWA mapping for fitting mixed models. Genes with associated SNPs in cis (150kb and 500kb from the gene in *Sorghum* and *Setaria,* respectively) and Bonferroni threshold (-log_10_ P > 7) were considered significant.

## Supporting information

Supplemental Data Set 3

Supplemental Data Set 2

Supplemental Data Set 1

## Acknowledgements

We wish to thank the Bellwether Phenotyping Facility (RRID:SCR_019049) at the Donald Danforth Plant Science Center for support with equipment operation and troubleshooting. We would also like to thank John Gierer, Skyler Mitchell, Abigail Eaker, Aarati Jukevar, Darren O’Brien, and Robert Lowery for assistance with conducting the phenotyping experiments and Avril Harder for lifting over co-ordinates between Setaria genome versions. And we thank Elizabeth Haswell for assistance with editing and structuring the manuscript.

## Author Contributions

MJF, LCh, MD, JFB, JTL, ADBL, NS, and IB contributed to experimental design and supervision. PB, CL, EA, GZ, PO, HJ, MJF, LCh, LCo, AH, PZE, MD, JFB, DB, JS, and NS contributed to sampling, sample processing, and data generation. PB, CL, GZ, PO, MJF, LCo, PZE, NF, JTL, ADBL, ABC, TCM, NS, and IB analyzed and interpreted the data. PB conducted the literature review. PB and IB wrote the manuscript. PB, CL, EA, GZ, PO, HJ, MJF, AH, JFB, NF, DB, JTL, ADBL, and ABC edited/reviewed the manuscript. JS, ADBL, ABC, TCM, NS, and IB obtained the funding. All authors read and approved the final manuscript.

## Supplementary Material

**Supplementary Figure 1.** Validation of genome-wide association (GWA) mapping and meta-analysis [multi-variate adaptive shrinkage (MASH)] workflow using known pericarp color locus *yellowseed1* in *Sorghum bicolor*.

**Supplemental Figure 2.** Phenotypic distribution of four plant water use efficiency traits over the experimental time course in *Setaria viridis*.

**Supplemental Figure 3.** Phenotypic distribution of four plant water use efficiency traits over the experimental time course in *Sorghum bicolor*.

**Supplemental Figure 4.** Identification and removal of plant size outliers in *Sorghum bicolor* by hierarchical clustering of growth trajectories, and the resulting effect on broad-sense heritability of estimated plant area.

**Supplemental Figure 5.** Population structure of the three mapping panels visualized as principal components.

**Supplemental Figure 6.** Genome-wide and local patterns of linkage disequilibrium (LD) decay in the *Setaria* and *Sorghum* mapping panels.

**Supplemental Figure 7.** Counts of syntenic and non-syntenic loci reaching significance in the Bayesian (MASH) meta-analysis.

**Supplemental Figure 8.** Pairwise correlations among four plant-level water use efficiency (WUE) traits across experimental days in *Setaria viridis*.

**Supplemental Figure 9.** Pairwise correlations among four plant-level water use efficiency (WUE) traits across experimental days in *Sorghum bicolor*.

**Supplemental Data Set 1.** Experimental growing conditions and summary climate data for all experiments conducted in the Bellwether high-throughput phenotyping platform.

**Supplemental Data Set 2.** Plant water-use efficiency traits across all experiments.

**Supplemental Data Set 3.** Syntenic blocks across 19 plant genomes.

**Supplementary Table S1.** Mapping population used for genome-wide association mapping and meta-analysis in *Setaria* and *Sorghum* in each experiment.

**Supplementary Table S2.** Genotype-mean based broad sense heritability estimates for plant water use efficiency related traits in *Setaria* and *Sorghum*.

**Supplementary Table S3.** Significantly associated SNPs in *Setaria* genome-wide association mapping across experiments.

**Supplementary Table S4.** Significantly associated SNPs in *Sorghum* genome-wide association mapping across experiments.

**Supplementary Table S5.** Significantly associated SNPs in Bayesian meta-analysis, multivariate adaptive shrinkage (MASH).

**Supplementary Table S6.** ScQTL detected as significant in meta-analysis for plant-level water use efficiency traits in *Setaria* and *Sorghum*.

**Supplementary Table S7.** Cis-expression QTL mapping of genes in scQTL in *Setaria*.

**Supplementary Table S8.** Cis-expression QTL mapping of genes in scQTL in Sorghum.

**Supplementary Table S9.** Genes in the interval of significantly associated *Setaria* SNPs in MASH.

**Supplementary Table S10.** Genes in the interval of significantly associated *Sorghum* SNPs in MASH.

**Supplementary Table S11.** *Setaria* ortholog genes that overlap with candidate genes in Ferguson et al. (2021) or Pignon et al. (2021) or known *Arabidopsis* orthologs with water use efficiency related functions.

**Supplementary Table S12.** *Sorghum* ortholog genes that overlap with candidate genes in Ferguson et al. (2021) or Pignon et al. (2021) or known *Arabidopsis* orthologs with water use efficiency related functions.

**Supplementary Table S13.** *Setaria viridis* accessions phenotyped in this study for water use efficiency.

**Supplementary Table S14.** *Sorghum bicolor* accessions phenotyped in this study for water use efficiency.

**Supplementary Table S15.** *Setaria viridis* accessions used in this study for transcriptomics.

**Supplementary Table S16.** *Sorghum bicolor* accessions used in this study for transcriptomics.

## Data availability

Bellwether images can be accessed through BioImage archive (https://doi.org/10.6019/S-BIAD4637; <u>private link</u> prior to publication). RNA-seq data have been deposited in the Joint Genome Institute Data Portal (<u>data.jgi.doe.gov</u>; Project IDs: 1255697, 1260374, 1260376, 1260378, 1260380, 1260382, 1260384, 1260386).

Scripts used in the paper are available in the GitHub repository: https://github.com/prashantbhandari87/setaria-sorghum-wue

