## Supplementary Figure for "Tag-teaming to map a tough trait: Multiple syntenically conserved QTL underlie water use efficiency in *Setaria* and *Sorghum*"

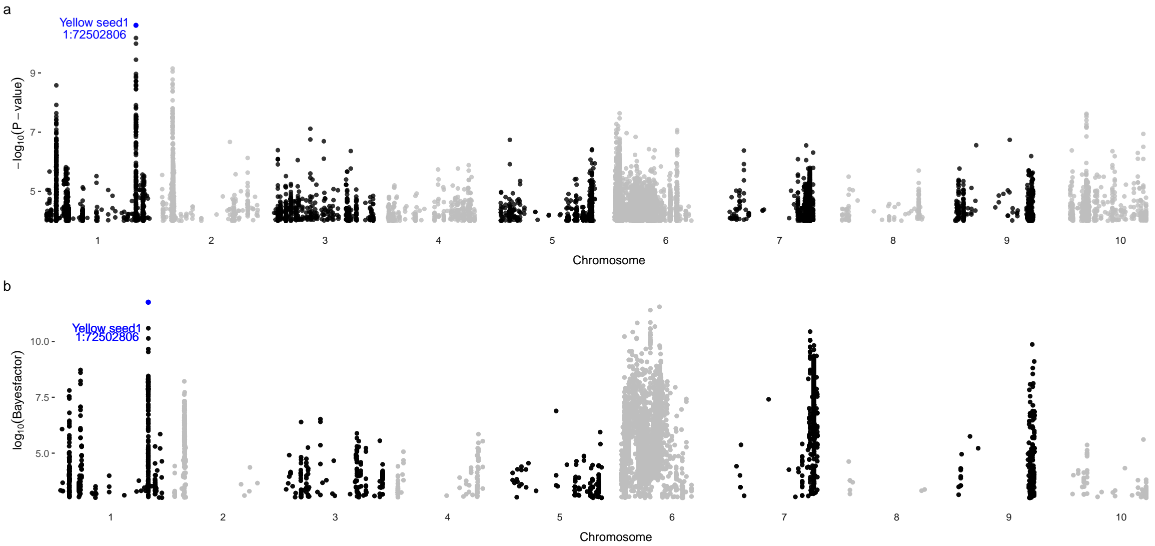


Supplemental Figure 1: Validation of (a) genome-wide association (GWA) mapping and (b) meta-analysis [multi-variate adaptive shrinkage (MASH)] workflow using known pericarp color locus, *yellowseed1*, in *Sorghum*. In GWA mapping, the single nucleotide polymorphism (SNP) with lowest p-value was inside the underlying causal gene- Sobic.001G397900. For MASH, along with pericarp color, all agronomic traits present in Brenton et al. (2016) were jointly analysed, which showed the top SNP detected in GWA mapping (or the locus) was significant for only one condition i.e. no effect of this loci on other traits were observed. This was consistent with phenotypic correlation between pericarp color and other traits used for validating MASH workflow. This validated the MASH workflow to detect condition or treatment specific effects in these populations.

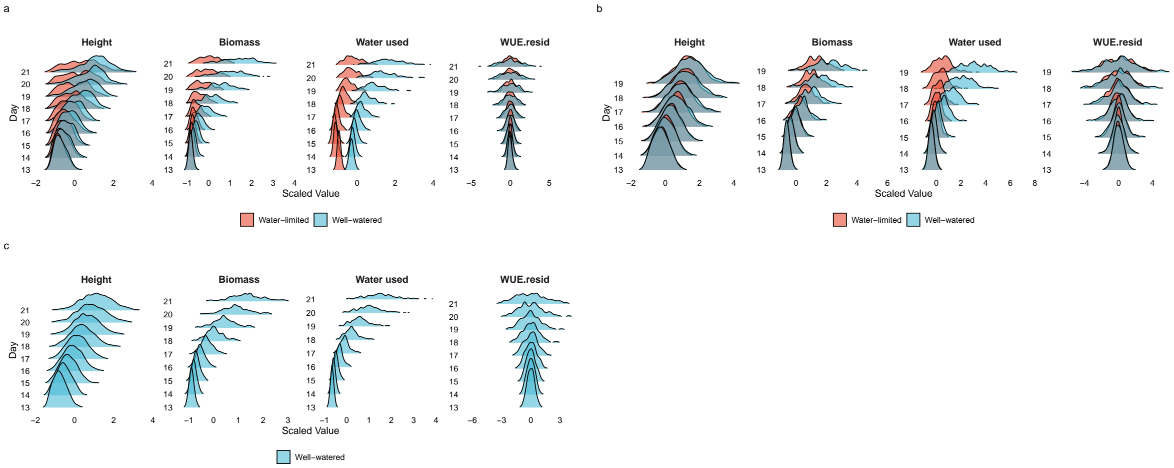


Supplemental Figure 2: Phenotypic distribution of four plant water-use efficiency traits across different time points in *Setaria*. Distribution of different experiments are shown in (a) IB004 (b) IB008 and (c) IB007. Color represents different treatments. Plants were phenotyped in Bellwether phenotyping facility at Donald Danforth Plant Science Center. Height and Biomass were estimated from image analyis using PlantCV. Water used was estimated using gravimetric method daily. WUE.resid is a residual of a linear model from regression between biomass and water used. The y-axis shows z-score normalization (mean=0, s.d=1) of each phenotype. Day represents number of days after planting. (Supplementary table S1)

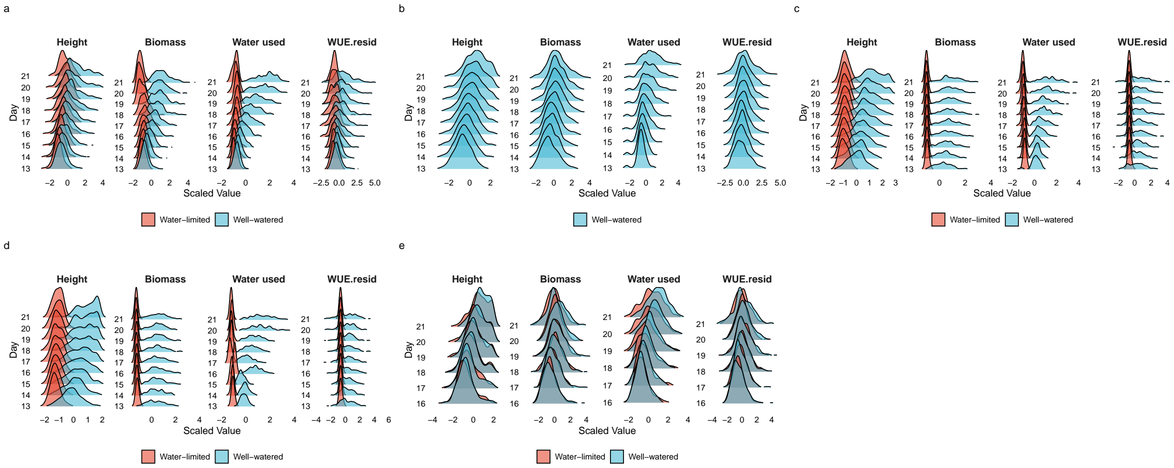


Supplemental Figure 3: Phenotypic distribution of four plant water-use efficiency traits across different time points in *Sorghum*. Distribution of different experiments are shown in (a) TM022 (b) TM026 (c) TM027 (d) TM028 and (e) IB009. Color represents different treatments. Plants were phenotyped in Bellwether phenotyping facility at Donald Danforth Plant Science Center. Height and Biomass were estimated from image analyis using PlantCV. Water used was estimated using gravimetric method daily. WUE.resid is a residual of a linear model from regression between biomass and water used. The y-axis shows z-score normalization (mean=0, s.d=1) of each phenotype. Day represents number of days after planting. (Supplementary table S1)

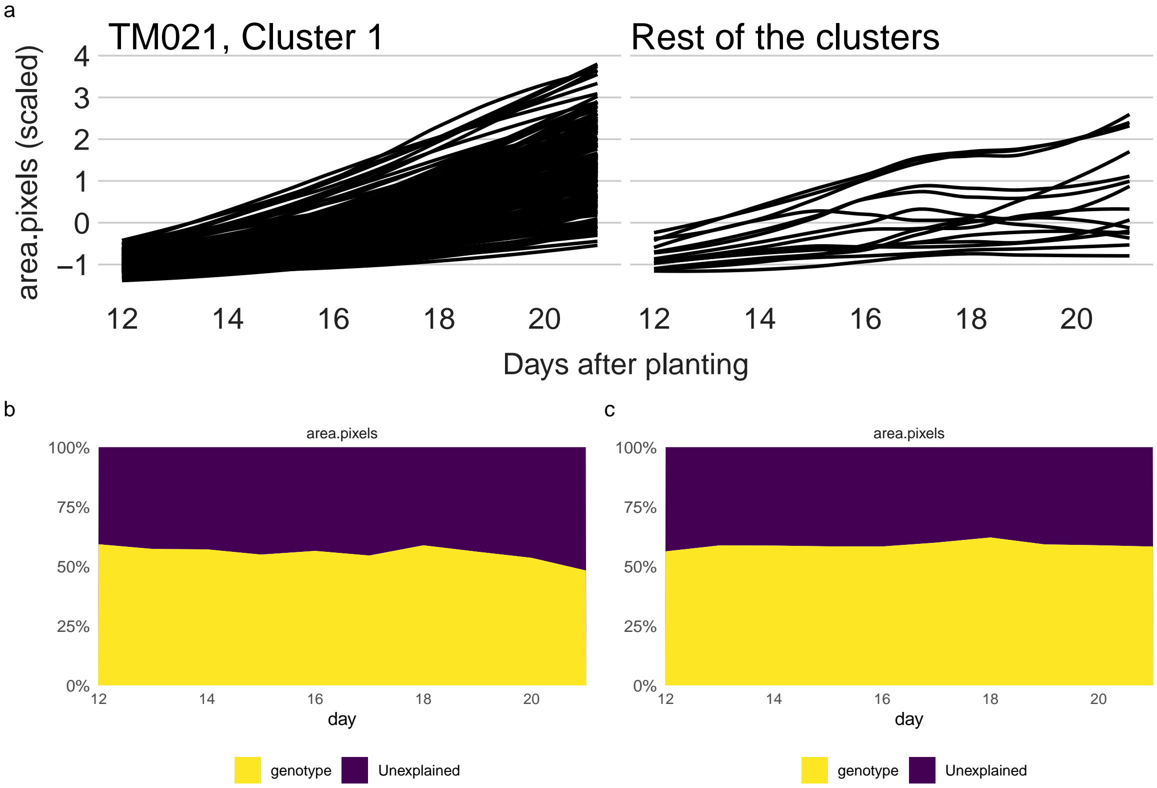


Supplemental Figure 4: Removal of plant size outliers in *Sorghum*. Hierarchical clustering was done to group plants based on growth shape using the dynamic time warping algorithm. Growth curves within each cluster were examined to assess the impact on biomass heritability, and outliers were removed from subsequent analysis. (a) Growth curve representing biomass (estimated with pixel area) in cluster 1 (left) and in rest of the clusters (right), which showed outlier patterns. (b) Heritability estimates with outliers (left) and without outliers (right). Removal of outliers improved the heritability estimates.

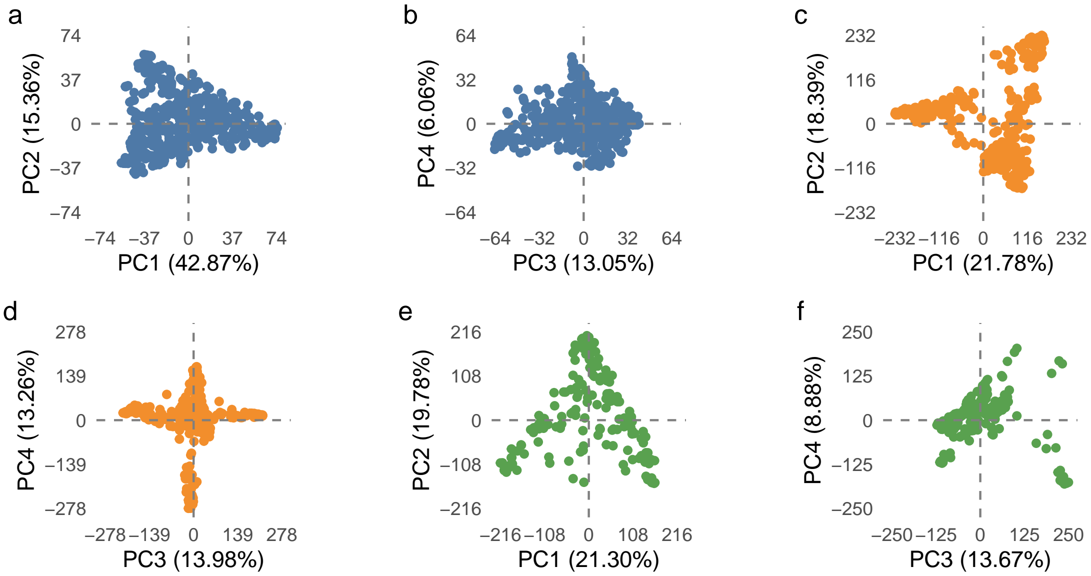



Supplemental Figure 5: Population structure visualized as principal components in three diversity panels. (a) PC1 vs PC2 and (b) PC3 vs PC4 in Setaria diversity panel (SDP). (c) PC1 vs PC2 and (d) PC3 vs PC4 in Sorghum bioenergy association panel. (e) PC1 vs PC2 and (f) PC3 vs PC4 in GATES panel. Color represents different populations.

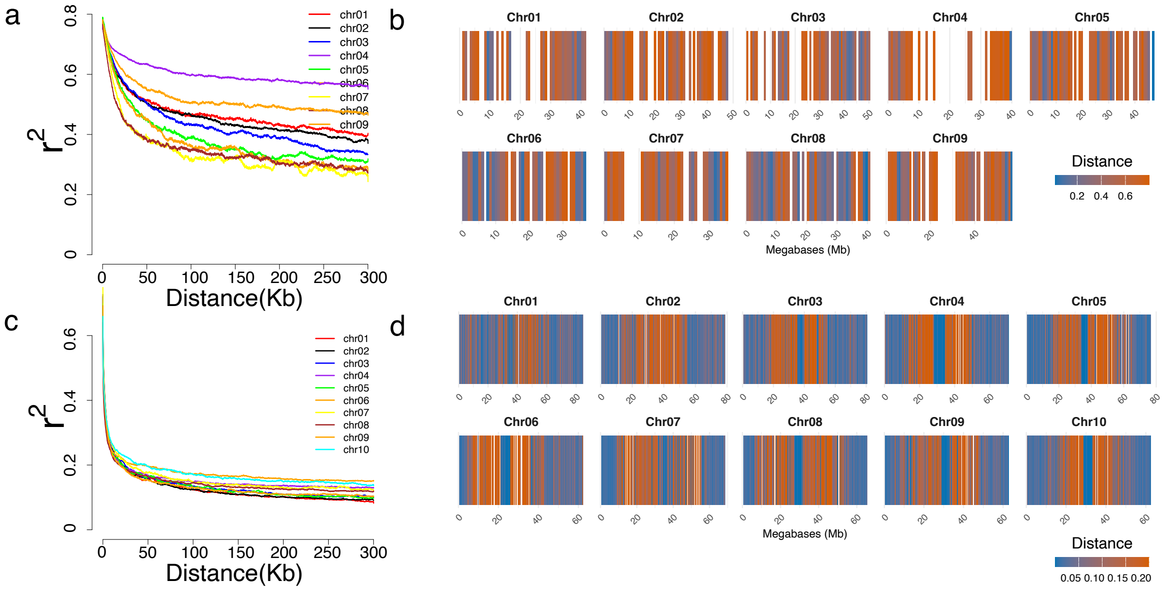



Supplemental Figure 6: Linkage disequilibrium (LD) decay in *Setaria* and *Sorghum*. LD decay was first calculated at the chromosome level (a) in *Setaria* and (c) in *Sorghum*, and separately local LD was estimated in a sliding window approach (b) in *Setaria* and (d) in *Sorghum*. A window of 1 Mb and step-sizes of 800 kb and 200 kb were used for *Setaria* and *Sorghum* populations respectively.

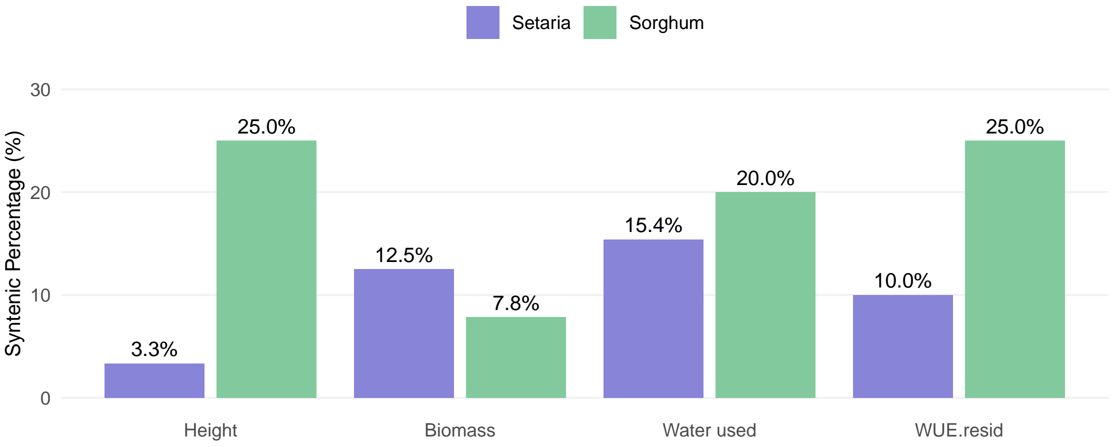


Supplemental Figure 7: Number of syntenic and non-syntenic loci identified as significant in Bayesian meta-analysis [multi-variate adaptive shrinkage (MASH)]. Color represents different species

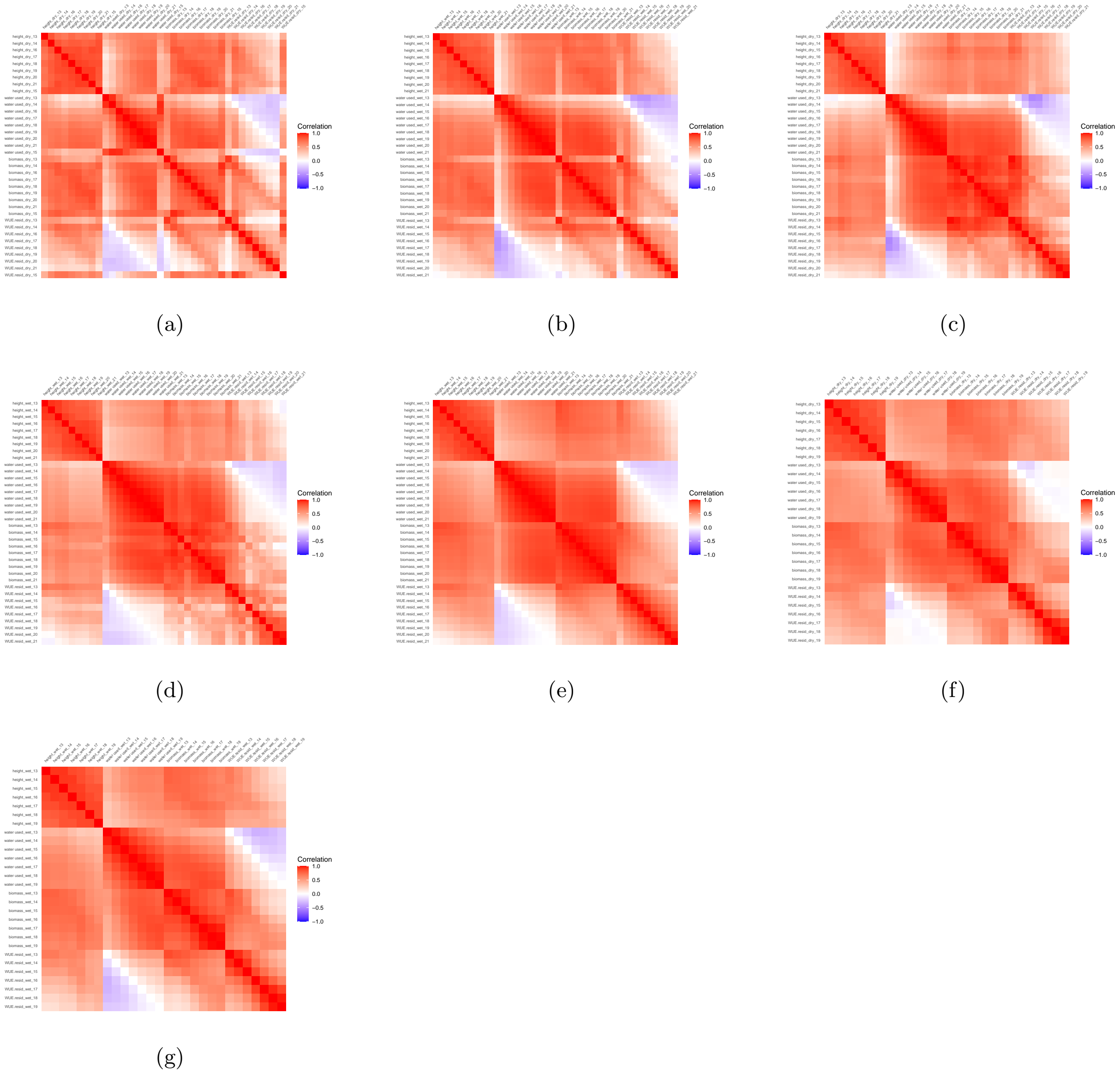


Supplemental Figure 8: Correlation between four phenotypes across experimental days for a given treatment. Dry and wet represents water-limited and well-water treatments respectively. The number at the end of variable name represents days after planting. Color represents strength of correlation in *Setaria*. Experiments (a) IB004 water-limited (b) IB004 well-watered (c) IB005 water-limited (d) IB005 well-watered (e) IB007 well-watered (f) IB008 water-limted (g) IB008 well-watered are shown

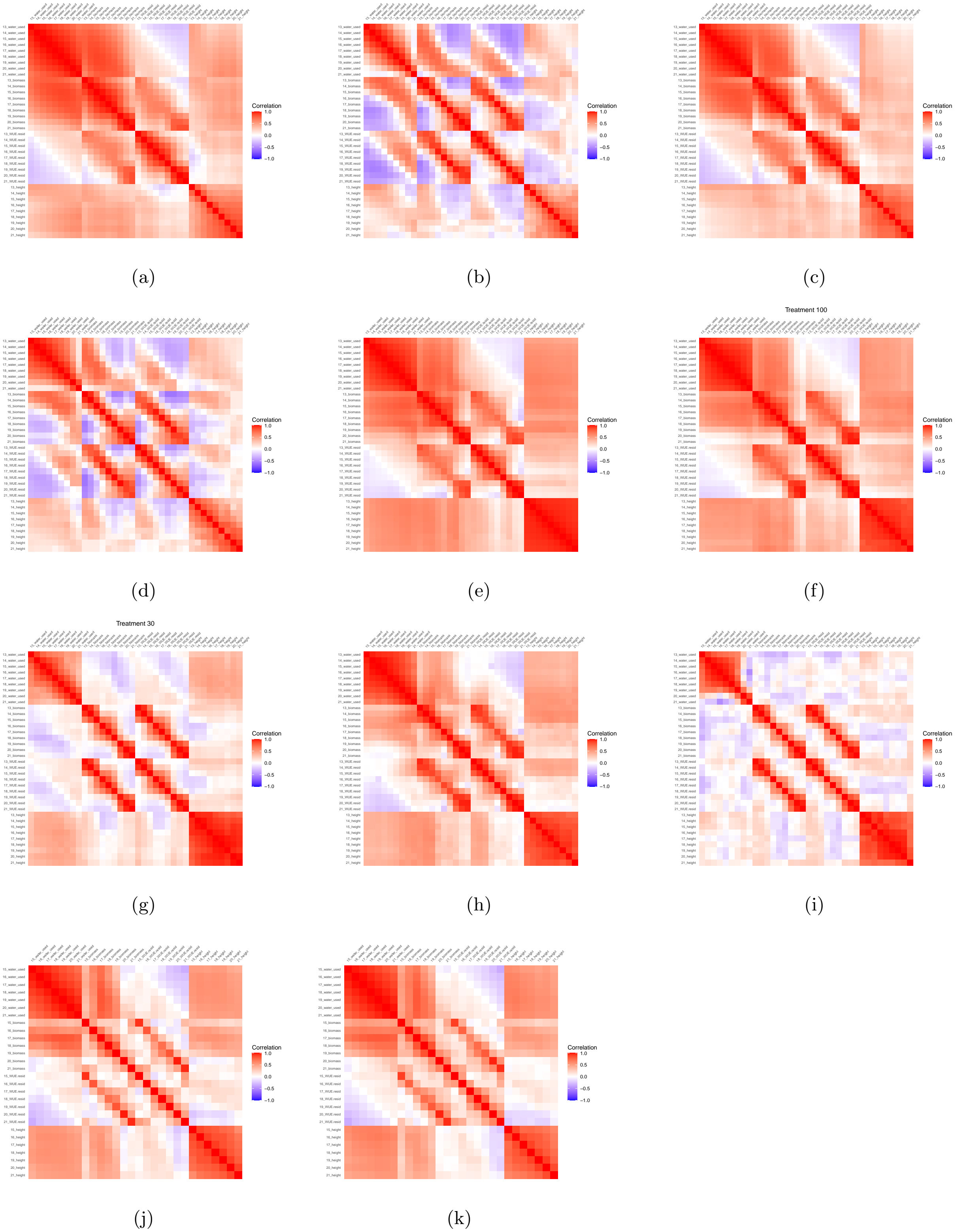


Supplemental Figure 9: Correlation between four phenotypes across experimental days for a given treatment. Color represents strength of correlation in *Sorghum*. Experiments (a) TM021 water-limited (b) TM021 well-watered (c) TM022 water-limited (d) TM022 well-watered (e) TM026 well-watered (f) TM027 water-limted (g) TM027 well-watered (h) TM028 water-limted (i) TM028 well-watered (j) IB009 water-limited (k) IB009 well-watered are shown
